# Genotype-dependent differential chromatin accessibility and gene expression under salinity stress in chickpea

**DOI:** 10.64898/2026.12.08.772170

**Authors:** Shubhangi Singh, Rohini Garg

## Abstract

Upon exposure to abiotic stresses plants induce stress responses which in turn confers tolerance and better chances of survival. Within the same species, these responses can vary among different genotypes making them either susceptible or resilient to the stress conditions. Chickpea is one of the major crop plant whose growth and yield is impacted by various biotic or abiotic stresses with salinity being one of the major contributors. In this study, we selected salt-sensitive and salt-tolerant genotypes to understand the molecular mechanisms underlying salinity stress responses and the difference between the two genotypes that might contribute towards the differential response to salinity stress. We performed ATAC-seq to identify genome-wide accessible regions in both genotypes under control as well as salt-stressed conditions followed by integration with gene expression data to observe the role of regulatory elements in gene expression. We have also associated activating histone marks to investigate their association with accessible chromatin regions in the two genotypes under control and salt-stress conditions. The analyses identified few candidate genes associated with root growth, transporter activity, cell wall remodelling and detoxification processes that highlight the genotype-dependent stress responses in chickpea.

## INTRODUCTION

Chickpea (*Cicer arietinum* L.) is an important legume crop, valued both agriculturally and for its nutritional content. Abiotic and biotic stresses, including extreme temperatures, drought, salinity, flooding and insect-pest attack, limit its growth and reduce yield (Zhang *et al*., 2025). Soil salinity is one of the major constraints on chickpea productivity. It alters root and shoot growth, affects flowering, pollen and seed development, causes the accumulation of reactive oxygen species and changes stomatal conductance (Wu *et al*., 2026; Aman *et al*., 2025; Kumar *et al*., 2020, Flowers *et al*., 2010). Many studies have sought to understand the molecular basis of these responses by identifying the gene networks and regulatory cascades that determine whether a plant is sensitive or tolerant to environmental cues (Rajkumar *et al*., 2020; Gupta and Garg, 2023; Gupta and Garg, 2025; Singh *et al*., 2023). Beyond transcriptional changes, reversible epigenomic mechanisms, such as DNA methylation, histone modifications and chromatin remodeling also play a major role in regulating gene expression under stress (Ma *et al*., 2025). In addition, *cis*-regulatory elements such as enhancers, silencers and insulators have been proposed to shape plant responses to stress (Schmitz *et al*., 2022; Marand *et al*., 2023). Because these elements lie in the accessible chromatin, mapping chromatin accessibility offers a direct way to locate them genome-wide.

A range of genome-wide assays has been developed to probe the non-coding portions of the genome and to understand how gene regulation and its regulators interact. ChIP-seq maps histone/TF-DNA interactions (Barski *et al*., 2007; Johnson *et al*., 2007), MNase-seq reveals nucleosome positioning (Mavrich *et al*., 2008), and DNase-seq, FAIRE-seq and ATAC-seq profile chromatin accessibility (Boyle *et al*., 2008; Giresi *et al*., 2007; Buenrostro *et al*., 2013). Among these, ATAC-seq uses Tn5 transposase to cut and tag open chromatin, and it has been applied in bulk and single-cell formats in several plant species, including *Arabidopsis thaliana*, *Medicago truncatula*, *Oryza sativa* and *Solanum lycopersicum* (Lu *et al*., 2017; Lu *et al*., 2018; Maher *et al*., 2018; Buenrostro *et al*., 2015; Garg *et al*., 2025; Garg and Jain, 2026). Combined with other omics data, ATAC-seq reveals dynamic changes in chromatin architecture (Garg *et al*., 2025; Garg and Jain, 2026). Histone marks at particular loci indicate whether a region is associated with transcriptional activation or repression, which helps classify regulatory sites, such as enhancers, promoters and insulators (Barski *et al*., 2007; Heintzman *et al*., 2007; Heintzman *et al*., 2009). Regulatory elements located in accessible chromatin can influence the transcription of nearby genes, either directly or indirectly, and integrating chromatin accessibility with RNA expression data helps resolve these regulatory relationships (Morales-Cruz *et al*., 2026).

Integrated ATAC-seq and transcriptome analyses have been used to examine how chromatin accessibility shapes gene regulation under salt stress in *Tritipyrum* (Tian *et al*., 2024), under drought and salt stress in potato (Wen *et al*., 2025), and under salt and hormone treatments in poplar (Wang *et al*., 2023) and cold stress in cotton (Yang *et al*., 2025). Chromatin dynamics under stress can also differ between genotypes. For example, DNase I-seq in drought-sensitive (IR64) and drought-tolerant (N22) rice cultivars showed that DHSs were enriched around TSSs and promoters, and that stress-induced changes in these DHSs were positively correlated with upregulation of drought-responsive genes, with differences between cultivars (Rajkumar *et al*., 2024). DHSs overlapped with activating histone marks (H3K4me1, H3K4me3 and H3K27ac), and genes with DHSs in their TSS and promoter regions were highly expressed (Rajkumar *et al*., 2024). Another study in apple identified 240 genes with both increased expression and increased chromatin accessibility under drought stress by integrating ATAC-seq and RNA-seq data (Wang *et al*., 2022). In Arabidopsis and other Brassicaceae, TSS-proximal transcription factor binding sites in broadly accessible chromatin were recently associated with rapid transcriptional responses to abiotic stress (Morales-Cruz *et al*., 2026).

Chickpea (*Cicer arietinum* L.) is a salt-sensitive legume, but its tolerance to salinity stress varies among genotypes (Flowers *et al*., 2010). The regulatory basis of genotype-dependent salt tolerance remains largely unexplored, and chromatin accessibility data for chickpea roots under salinity are lacking. To address this, we used ATAC-seq to map accessible chromatin regions (ACRs) genome-wide in roots of salt-sensitive (SS) and salt-tolerant (ST) chickpea genotypes under control and salt-stress conditions. We identified differentially accessible regions (DARs) between genotypes and under salinity stress. We integrated these data with RNA-seq to identify differentially expressed genes (DEGs) whose expression changes coincided with changes in accessibility, which are likely candidates for direct regulation at the chromatin level. Motif enrichment analysis of these DARs identified transcription factors that may drive the salinity response, and GO enrichment of the associated genes was used to identify the biological processes involved. Together, this study provides insight into genotype-specific regulatory responses to salinity and identifies candidate regulatory regions and transcription factors that could be targeted to improve salt tolerance in chickpea.

## RESULTS

### Comparative genome-wide profiling of chromatin accessibility across chickpea genotypes

In order to understand differences in chromatin accessibility between salinity sensitive (SS) and tolerant (ST) chickpea genotypes, we analysed roots of 16-day old chickpea seedlings under control (SS-c and ST-c) and salinity stress (ST-c and ST-t) via ATAC-seq. A total of around 590 million high quality reads (150 bp each) were obtained for ATAC-seq and input samples after sequencing. The high-quality trimmed reads were mapped onto chickpea genome (Garg *et al*., 2022) (**Supplementary Table S1**) with high co-relation between samples (**Supplementary Fig. 1a**) and a FRiP score in the range of 0.1 - 0.15 (**Supplementary Fig. 1b**). A total of 2,59,860 accessible chromatin regions (ACRs) of an average size range 300 bp – 500 bp were obtained across all samples (**Supplementary Fig. 1c**), wherein 15,611 common peaks in SS-c; 22,198 in SS-t; 22,460 in ST-c; and 27,102 in ST-t were identified (**Supplementary Fig. 1c, Supplementary Table S2**).

The chromosomal distributions of identified ACRs showed no chromosomal preference for accessibility in all the four conditions (**Figure 1a**). The ACR distribution in genomic features (intergenic, intronic, exonic, TTS or promoter-TSS region) revealed the highest number of ACRs in intergenic regions (77-89%) as compared to genic regions (promoter-TSS, exonic, intronic or TTS regions) (**Figure 1b)**. Interestingly, higher percentage of ACRs were found in genic and promoter regions in the ST genotype (∼5, 4, 0.75 and 7.7%), in comparison with SS genotype (0.45, 1.66, .31, and 5.11%) under control conditions and similar trend was observed under salinity stress conditions (**Figure 1b**). However, the differences in ACR distribution either in intergenic or genic regions between control or treated conditions in the ST genotype were not significant as compared to SS genotype, which showed increase in ACRs in genic and promoter regions and decrease in intergenic regions. These results suggested genotype-dependent changes in chromatin accessibility in response to salinity stress. The read density plots highlighted higher chromatin accessibility within the genic regions as compared to flanking regions, while read density was higher at the boundaries of intergenic regions (**Figure 1c**). A similar decrease in chromatin accessibility was observed under stress conditions in the sensitive genotype, whereas there was no significant difference between ST-c and ST-t conditions (**Figure 1c**).

**Figure 1:**
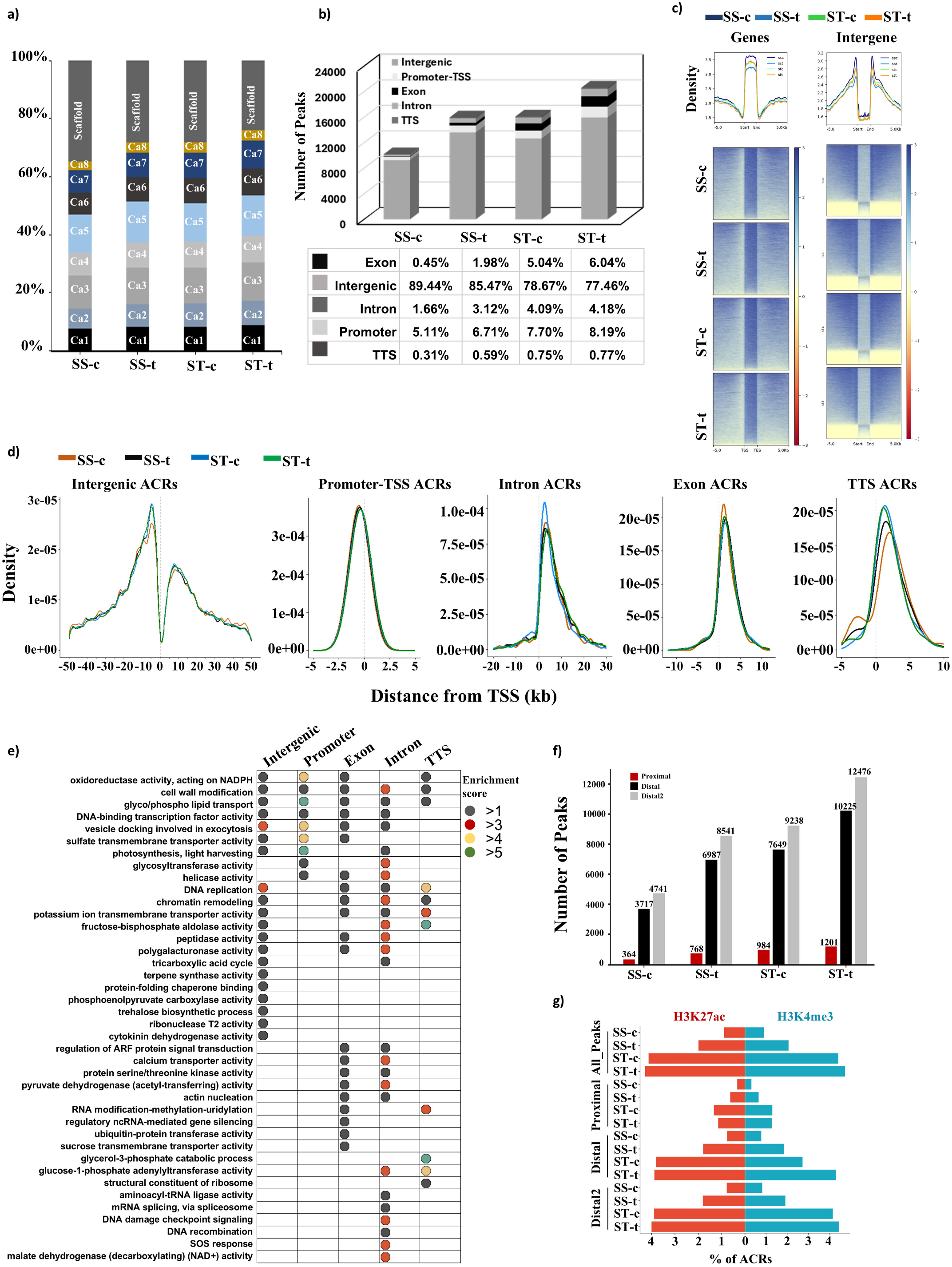
ATAC seq peak distribution in different genomic regions. **(a)** Chromosomal distribution of ATAC-seq peaks (ACRs) identified in sensitive (SS) and tolerant (ST) chickpea genotypes under control (SS-c, ST-c) and salinity stress treatment (SS-t, ST-t). **(b)** Genomic region distribution of ACRs in SS-c, ST-c, SS-t and ST-t in exonic, intronic, transcription stop site (TTS), promoter-TSS (-5kb/+5kb) and intergenic regions, **(c)** Read density distribution in genic regions in all four samples, **(d)** Peak density distribution in ACRs of different samples in various genomic context regions centred on the TSS region, **(e)** GO enrichment of all ACRs identified in different genomic regions, **(f)** Distribution of ACRs identified in SS-c, ST-c, SS-t and ST-t into proximal (2kb), distal (2-20kb) and distal2 (20-50kb) regions, **(g)** Percentage of all ACRs, ACRs in proximal, distal and distal2 regions with H3K27ac and H3K4me3 regions identified previously.

To examine the regulatory relevance of these ACRs, we first characterized their density across genomic contexts according to their distance from the respective features (**Figure 1d**). Promoter-TSS ACRs were tightly clustered within ±2.5 kb of the TSS; exonic and transcription termination site (TTS) ACRs were located within ±5 kb; and intronic ACRs were distributed within ±10 kb, while intergenic ACRs extended up to ±20 kb. Because ACRs in all of these contexts lie within a limited distance of nearby genes, we reasoned that they could plausibly influence the transcription of the respective genes. Next, we performed gene ontology (GO) enrichment analysis separately for ACRs in each genomic feature (intergenic, promoter-TSS, exonic, intronic and TTS). Genes involved in processes like oxidoreductase activity, phospholipid transport, cell wall modification, transcription factor activity, vesicle docking involved in exocytosis showed chromatin accessibility in all genomic regions (**Figure 1e**). ACRs in the promoter regions were enriched for genes involved in sulfate transmembrane transporter activity, photosynthesis, glycosyltransferase activity and helicase activity. Genes involved in chromatin remodeling, helicase activity, replication, potassium ion transport, calcium ion transport, sucrose transport regulation of ARF protein signalling, polygalaturonase activity and actin ubiquitination harbour ACRs in their exonic regions (**Figure 1e**). Of these, biological processes like chromatin remodeling, aldolase activity, and calcium transporter activity had higher enrichment for intronic ACRs as compared to other genomic context ACRs, whereas some ACRs in intronic regions were uniquely enriched and associated with DNA damage checkpoint, SOS response and malate dehydrogenase activity processes (**Figure 1e**, **Supplementary Fig. 1d**).

*Cis*-regulatory elements are commonly classified according to their distance from the genes they control. Proximal elements are located near the transcription start site (TSS), whereas distal elements, such as enhancers, can regulate gene expression from considerably greater distances, sometimes spanning tens of kilobases (Oka *et al*., 2017). In plants, chromatin accessibility studies have shown that proximal ACRs and distal ACRs can regulate cell-specific or stress-responsive regulation (Morales-Cruz *et al*., 2026). Given the distance distributions we observed for ACRs in different genomic contexts (**Figure 1d**), we classified ACRs to three categories: proximal (within ±2 kb of the gene), distal (±2-20 kb) and distal2 (±20-50 kb). We observed that higher percentage of proximal, distal or distal2 ACRs in the tolerant genotype as compared to the sensitive genotype (**Figure 1f**). The active enhancers are often associated with certain histone marks, especially H3K27ac and H3K4me3 (Candela-Ferre *et al*., 2024; Silver *et al*., 2024; Lu *et al*., 2019). Thus, we examined the overlap of ACRs with two histone marks, H3K4me3 and H3K27ac, which were previously profiled in chickpea (Liang *et al*., 2026). A higher percentage of ACRs in the tolerant genotype overlapped with these active marks than in the sensitive genotype (**Figure 1g**). Notably, a greater proportion of ACRs harbour active histone marks in salinity-treated samples as compared to control samples in the sensitive genotype as compared to tolerant genotype in proximal, distal or distal2 regions. In contrast, the proportion of distal ACRs marked by H3K4me3 was higher under salinity stress in the tolerant genotype.

### Identification and Characterisation of Salinity-Responsive Differentially Accessible Chromatin Regions in Chickpea

We further identified the regions that were differentially accessible across various comparisons i.e., control samples of both genotypes (ST-c vs SS-c), control and salt treated samples of both genotypes (SS-t vs SS-c or ST-t vs ST-c) and samples under salt stress of both genotypes (ST-t vs SS-t). A total of 12,206 ACRs were found to be differentially accessible (DARs) across all comparisons, of which 4136 for ST-c vs SS-c, 2937 for SS-t vs SS-c, 2566 for ST-t vs ST-c and 2567 for ST-t vs SS-t DARs were identified (**Supplementary Table S3a & b, Figure 2a**). HOMER annotation revealed higher percentage of DARs located in the intergenic region followed by exonic, promoter, intronic and TTS regions across all four combinations (**Figure 2b**). However, the fraction of DARs in exonic region was more in SS-t vs SS-c and ST-t vs ST-c comparison. Higher number of promoters DARs were observed for ST-t vs ST-c and ST-t vs SS-t comparisons. The distribution of DARs in proximal, distal and distal2 regions showed similar pattern of more DARs in distal2 region followed by distal and then proximal for all combinations (**Figure 2c**). DARs in distal and distal2 regions in SS-t vs SS-c showed greater overlap with H3K27ac and H3K4me3 than other comparisons (**Figure 2d**), mirroring the ACR distribution (**Figure 1g**). Although ACRs showed greater association with H3K27ac and H3K4me3 in ST genotype than in SS genotype (**Figure 1g**), the percentage of DARs associated with these marks was similar in SS-c vs ST-c and SS-t vs ST-t (**Figure 2d**). Together, the greater baseline association of ACRs with active marks in ST genotype may reflect a more permissive chromatin state in the tolerant genotype. By contrast, the similar association of DARs between genotypes suggests that the differential regions are tied to active marks through a conserved regulatory mechanism, rather than through a genotype-specific one.

**Figure 2:**
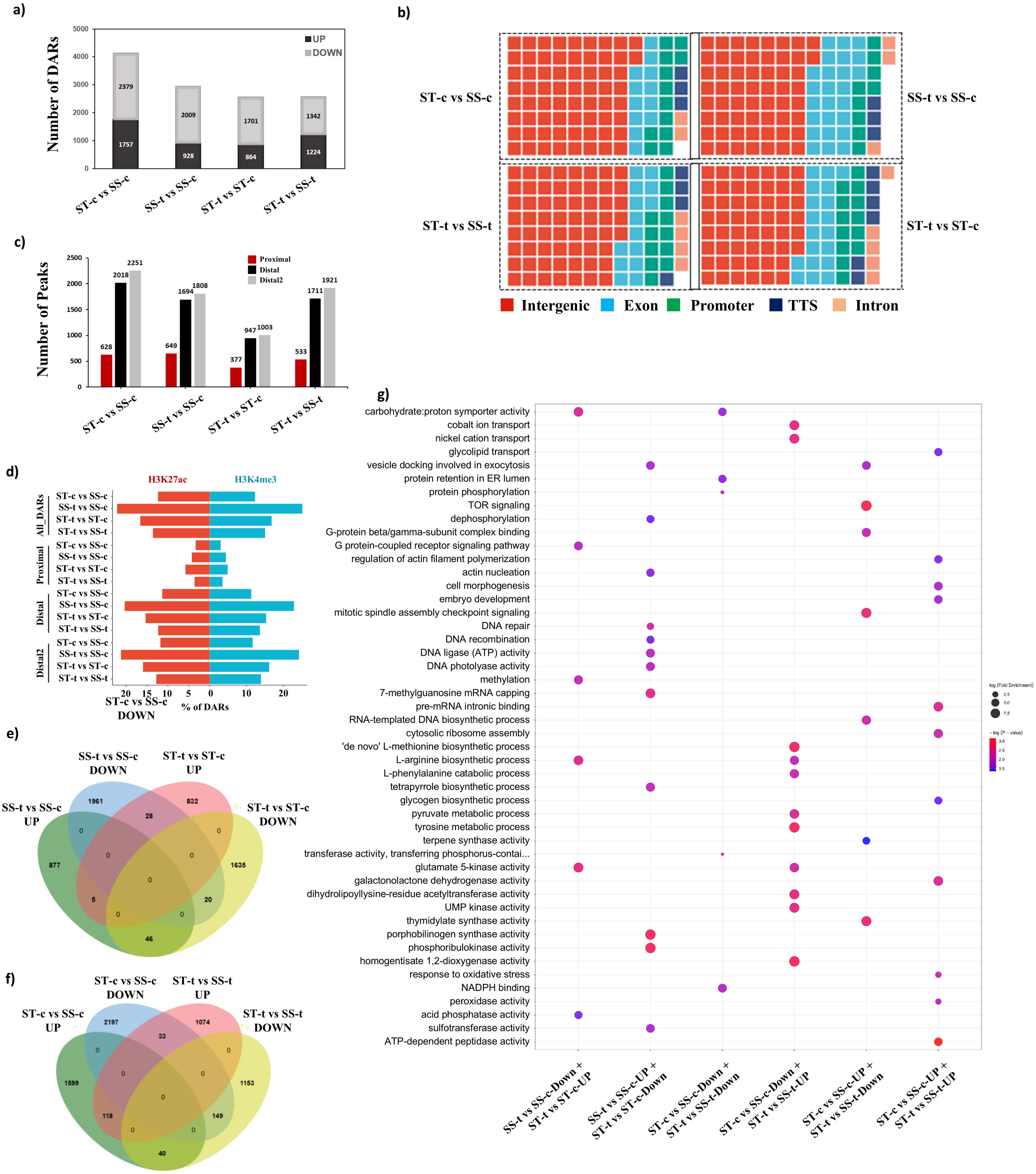
Differential ACRs distribution in different genomic regions. **(a)** Number of DARs identified in SS-t vs SS-c, ST-t vs ST-c, ST-c vs SS-c, ST-t vs SS-t. **(b)** Genomic region distribution of DARs across all comparisons in exonic, intronic, promoter (2kb) and intergenic regions, **(c)** Distribution of DARs into proximal (2kb), distal (2-20kb) and distal2 (20-50 kb) regions, **(d)** Percentage of all DARs, DARs in proximal, distal and distal2 regions with H3K27ac and H3K4me3 marks identified previously in chickpea, **(e)** Venn plot for DARs with higher (UP) or lower (Down) accessibility in treated samples as compared to control in SS and ST genotypes, **(f)** Venn plot for DARs with higher (UP) or lower (Down) accessibility in in ST genotype as compared to SS genotype under control or treatment conditions, **(g)** GO enrichment of all DARs overlapping in different comparisons as labelled on the X-axis.

We then assessed the overlap among the four comparisons, identifying both common and comparison-specific DARs. Of the 5503 DARs identified between the sensitive and tolerant genotypes, only 28 showed higher accessibility in the tolerant genotype and lower accessibility in the sensitive genotype under salinity stress, while 46 showed the opposite trend. Only 25 DARs showed a common change in accessibility in both genotypes, with 5 gaining and 20 losing accessibility (**Figure 2e**). Similarly, only a small fraction of DARs (267 of 6703) showed the same accessibility trend between genotypes under both control and treated conditions, with 118 showing increased accessibility and 149 showing decreased accessibility in both (**Figure 2f**). These findings suggest that most accessibility changes are specific to a genotype or condition, prompting us to examine the genes and regulatory pathways associated with these unique DARs (**Figure 2g, Supplementary Fig. 2**).

GO enrichment analysis of genes associated with DARs that gained accessibility in the tolerant genotype but lost accessibility in the sensitive genotype under salinity stress (28 DARs) revealed enrichment of acid phosphatase activity, glutamate-5-kinase activity, L-arginine biosynthesis, methylation, GPCR signaling and carbohydrate:proton symporter activity. In contrast, genes associated with DARs that gained accessibility in the sensitive genotype but lost accessibility in the tolerant genotype (46 DARs) were enriched for sulfotransferase activity, phosphoribulokinase activity, porphobilinogen synthase activity, mRNA capping, DNA repair and recombination, actin nucleation, and vesicle docking involved in exocytosis. Genes associated with DARs that lost accessibility only in the sensitive genotype (149 DARs) were enriched for NADPH binding, protein retention in the ER, carbohydrate:proton symporter activity and transferase activity. Notably, genes associated with DARs that gained accessibility only in the tolerant genotype under salinity stress were enriched for cobalt and nickel transport, biosynthesis of L-arginine, L-phenylalanine and L-methionine, pyruvate and tyrosine metabolism, glutamate kinase activity, lysine acetyltransferase activity and homogentisate 1,2-dioxygenase activity. GO analysis of genes associated with ACRs that gained accessibility in the tolerant genotype under control conditions but lost accessibility under salinity stress (40 DARs) showed enrichment for thymidylate synthase activity, terpene synthase activity, mitotic spindle checkpoint, transposon activity, TOR signalling and GPCR binding. Genes associated with ACRs that showed higher accessibility in the tolerant genotype than in the sensitive genotype under both control and salinity conditions (118 DARs) were enriched for peroxidase activity, peptidase activity, glycogen biosynthetic process, ribosome assembly, actin nucleation and glycolipid transport. In contrast, ACRs that gained accessibility uniquely in the tolerant genotype under salinity stress were associated with genes involved in cobalt and nickel transport, amino acid biosynthesis (L-arginine, L-phenylalanine and L-methionine), pyruvate and tyrosine metabolism, and lysine acetyltransferase activity. These processes were not enriched in the sensitive genotype, which suggests that the tolerant genotype activates a distinct set of metabolic and regulatory genes in response to salinity.

Because regulatory regions harbour binding sites for transcription factors (TFs) that control gene expression, we next identified TF binding sites within the DARs (**Figure 3a**). In the tolerant genotype, proximal DARs were significantly enriched for binding sites of the C2C2-GATA, C2H2, MADS, MYB, NAC, ABI3/VP1, C2C2-Dof and REM families, whereas distal DARs were enriched for C2C2-GATA, C2H2, HAP3, MADS and bZIP binding sites. Binding sites for the RAV family were uniquely enriched in proximal DARs of the tolerant genotype. In contrast, genic DARs were specifically enriched for binding sites of the ARID, mTERF, RWPRK, ARF, E2F/DP, SBP, TCP and WRKY families. The enrichment of distinct TF families in proximal, distal and genic DARs suggests that salinity-induced chromatin changes expose region-specific sets of TF binding sites, with stress-associated families such as MYB, NAC, bZIP, WRKY and ABI3/VP1 gaining access to proximal and distal regulatory regions in the tolerant genotype, which may contribute to its distinct transcriptional response. ARID is a part of the PEAT (<u>P</u>WWPs <u>E</u>PCRs <u>A</u>RIDs <u>T</u>RBs) complexes that mediate histone deacetylation and heterochromatin condensation and thereby facilitate heterochromatin silencing (Tan *et al*., 2018).

**Figure 3:**
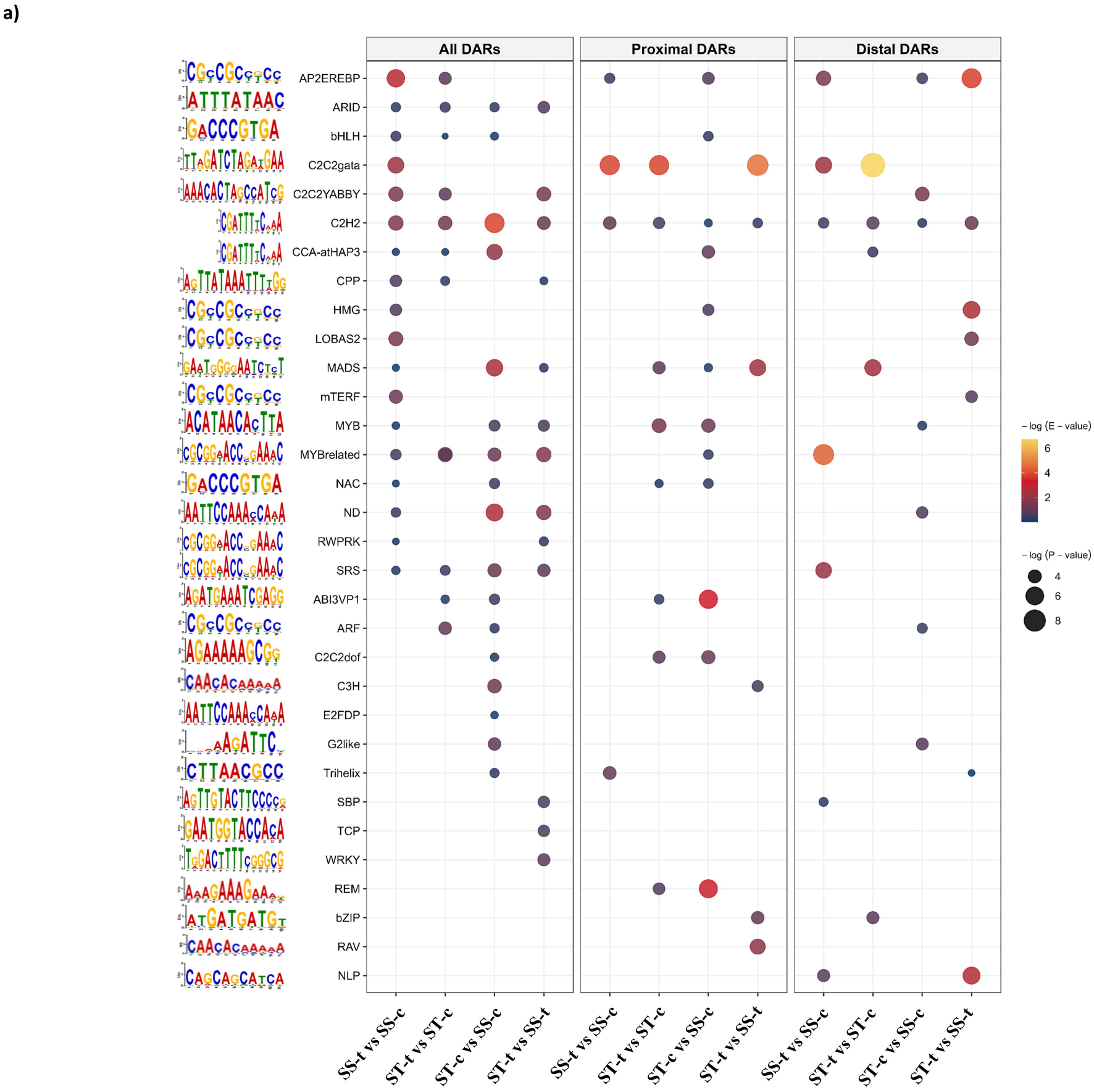
Binding motif analysis for identified DARs. **(a)** showing the transcription factor (TF) binding sites identified across all comparisons for all DARs followed by DARs that are positioned either proximal or distal to nearby genes.

### Comparative Analysis of Differential Gene Expression in Chickpea under Salinity Stress

We identified DEGs between genotypes under control conditions (ST-c vs SS-c) and genes responding to salt treatment within each genotype (SS-t vs SS-c; ST-t vs ST-c; ST-t vs SS-t). 4942 DEGs for ST-c vs SS-c, 1570 DEGs for SS-t vs SS-c, 389 DEGs for ST-t vs ST-c and 3558 DEGs for ST-t vs SS-t were identified (**Supplementary Table S4**). Overall, lesser number of DEGs were differentially expressed in ST genotype (389) as compared to SS (1570) consistent with least DARs in ST genotype under salinity stress (**Figure 4a**). More DEGs were identified between the two genotypes under control conditions (4,942) than under salinity stress (3,558). About 32% to 44% of these DEGs were unique to each comparison, while only 1593 DEGs were shared between the two genotypes in control and salinity stress (ST-c vs SS-c and ST-t vs SS-t, **Figure 4b**). However, only 59 DEGs, showed differential expression in both genotypes in response to salinity stress (ST-t vs ST-c and SS-t vs SS-c; **Figure 4b**), suggesting that the transcriptional response to salinity is largely genotype-dependent. The expression patterns of all DEGs across the four samples (SS-c, SS-t, ST-c and ST-t) based on FPKM values were categorised in 14 expression clusters (**Figure 4c**). Cluster-7, the largest, and cluster-5 showed higher expression in the tolerant and sensitive genotypes, respectively. Cluster-8 captured the salt response of the sensitive genotype, and cluster-6 captured genes downregulated by salt stress in the tolerant genotype. Clusters-1 and -2 contained genes potentially linked to salt tolerance, with expression specific to the tolerant genotype (cluster -1) or induced only in ST-t (cluster-2).

**Figure 4:**
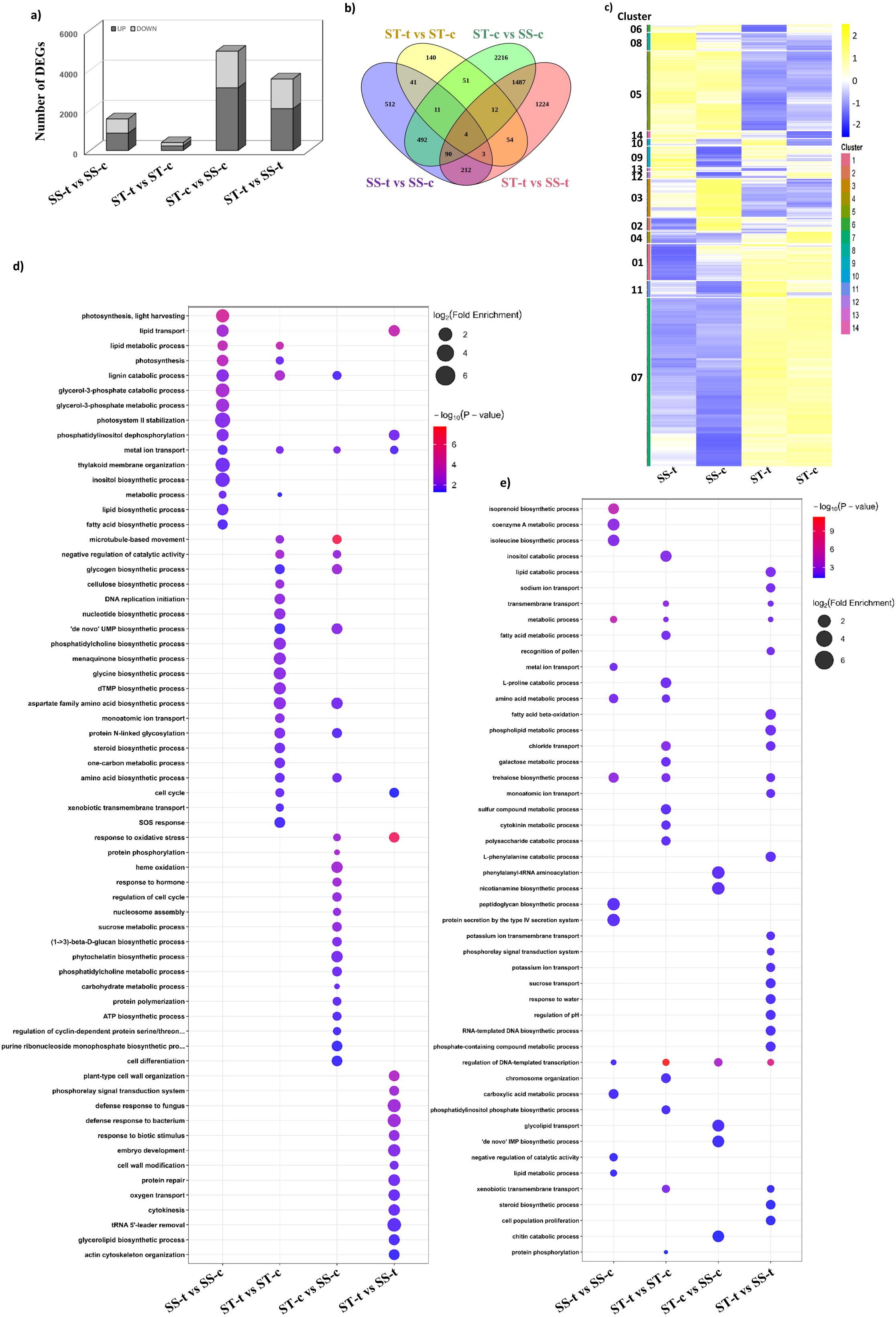
Differential gene expression analysis. **a)** Displaying the number of differentially expressed genes (DEGs) identified across all comparisons (up-regulated gene count is highlighted in dark grey whereas the number of down-regulated genes for each comparison are highlighted in light grey), **b)** Showing Venn plot for all DEGs obtained across every comparison, **c)** Heatmap representing clusters made based on the expression of all the DEGs per condition wherein yellow shade represents increase in expression and decrease in gene expression is represented in blue, **d)** Gene ontology (biological process) for DEGs upregulated in different comparisons, **e)** Gene ontology (biological process) for DEGs downregulated in different comparisons. The scale represents p-value, the size of the circle is directly proportional to the number of DEGs associated with a particular biological process.

Gene ontology (GO) analysis of up and down-regulated DEGs across the four comparisons (**Figure 4d, e**) showed that only a few biological processes were shared among comparisons for up-regulated genes, including lipid transport and metabolism, photosynthesis, metal ion transport, microtubule-based movement, cell cycle and response to oxidative stress. Between the control samples (ST-c vs SS-c), carbohydrate and sucrose metabolism, response to hormone, nucleosome assembly and cell cycle were up-regulated in the tolerant genotype, whereas glycolipid transport, chitin catabolism and tRNA aminoacylation were enriched among down-regulated genes. Nucleosome assembly and microtubule-based movement were particularly significant in ST-c vs SS-c, which may contribute to chromatin-level changes affecting gene expression, as well as influence cell division, expansion and transport. Genes responding to oxidative stress were up-regulated in the tolerant genotype under both control and salt conditions, suggesting that it may be primed to counter salt-induced stress. In contrast, sucrose transport, potassium ion transport and regulation of pH and water were enriched among genes down-regulated in ST-t vs SS-t, suggesting that the sensitive genotype relies more on increased expression of these genes under salinity.

### Integrative Profiling of Chromatin Accessibility and Gene Expression Reveals Genotype-Specific Regulation

To understand how accessibility changes relate to gene expression, we integrated the ATAC-seq and RNA-seq data. DEGs in all comparisons showed higher ATAC-seq read density in the genic region than in flanking regions, peaking at the TSS and TTS positions (**Figure 5a**). Density decreased in SS-t relative to SS-c, whereas ST-t showed reductions only at the TSS, TTS and flanks and not across the gene body, consistent with the few DEGs in ST-t vs ST-c. ST genotype showed lower density than SS genotype in genic regions under control conditions and in flanking regions under salinity stress. Classifying DARs by their distance from the DEGs (proximal, distal, distal2), we found the most DAR-DEGs in ST-c vs SS-c, followed by ST-t vs SS-t, SS-t vs SS-c and ST-t vs ST-c (**Figure 5b**). We then divided the DAR-DEGs of each comparison into four quadrants based on the direction of accessibility and expression change. DAR-DEGs were distributed fairly evenly across the four quadrants, indicating that changes in chromatin accessibility (up-up or down-down) do not uniformly predict changes in gene expression. Since, accessible regions can have activating or repressive effects depending on the bound TFs and chromatin context, these results suggest that additional regulatory layers contribute to the transcriptional differences observed.

**Figure 5:**
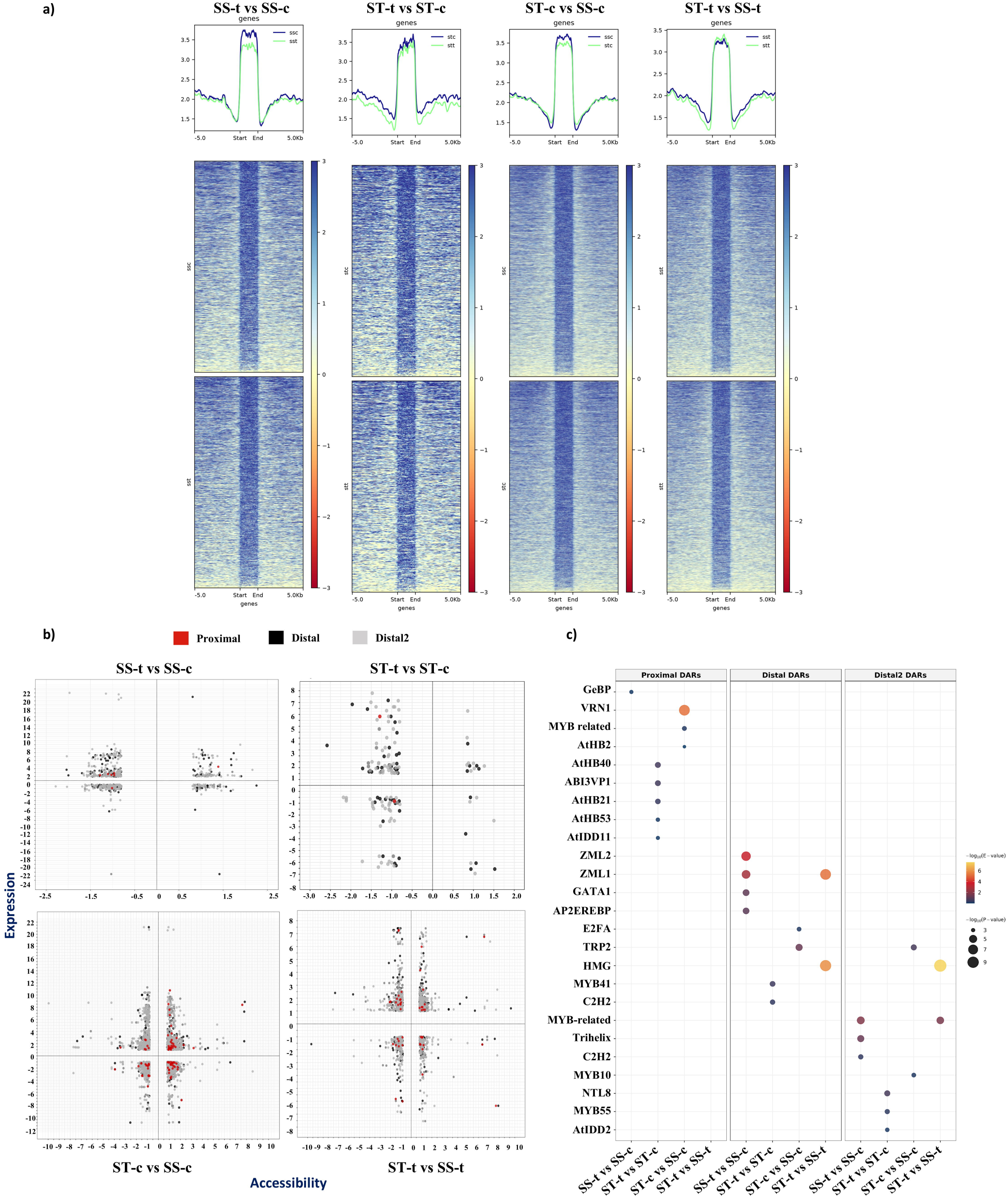
Regulation of gene expression by differentially accessible regions (DARs). **(a)** ATAC-seq read density plots across the genic regions of DEGs identified in the SS-t vs SS-c, ST-t vs ST-c, ST-c vs SS-c and ST-t vs SS-t comparisons, **(b)** Quadrant plots showing DEGs that harbour DARs in each comparison, **(c)** Motif enrichment in DARs located in the proximal, distal and dista!2 regions of DEGs.

To identify functions directly affected by chromatin accessibility, we performed GO enrichment of DAR-DEGs showing concordant changes in accessibility and expression (up-up or down-down). Three recurring themes emerged: root development, transport, and redox and detoxification processes, with DARs in different genomic regions associated with different gene classes. Within genotypes under salt stress (**Supplementary Fig. 3**), down-down DAR-DEGs in the sensitive genotype were enriched for transport-related processes, including cation transport, metal ion binding and potassium channel activity. The tolerant genotype showed fewer enriched terms, mainly among up-up DAR-DEGs: glycerol-3-phosphate dehydrogenase [NAD(P)+] activity, phenylpropanoid biosynthesis, serine-type endopeptidase activity and glucan endo-1,3-beta-glucosidase activity. Between genotypes under control conditions (**Supplementary Fig. 4**), DAR-DEGs with higher accessibility and expression in the sensitive genotype (ST-c vs SS-c; up-up) were enriched for lateral root development, root hair cell development and auxin polar transport, along with phosphate, sulfate and zinc transport and antioxidant, peroxidase and methylglyoxal detoxification functions. Those with higher accessibility and expression in the tolerant genotype (ST-c vs SS-c; down-down) were enriched for adaxial/abaxial polarity specification, anther wall development, amino acid and dicarboxylic acid transport and protein glutathionylation. Under salinity (ST-t vs SS-t), up-up DAR-DEGs were enriched for response to high light intensity, pentose-phosphate shunt and 6-phosphogluconolactonase activity, whereas molybdate transport, toxin catabolism and ion binding were enriched among down-down DAR-DEGs. These patterns suggest that DARs are associated with genes involved in root development, ion transport and redox-related processes.

TF motif enrichment in DARs differed with genomic region and comparison (**Figure 5c**). Proximal DARs showed weak enrichment, mainly of AtHB, ABI3/VP1 and AtIDD motifs in ST-t vs ST-c and VRN1 in ST-c vs SS-c. In contrast, distal DARs in the sensitive genotype’s salt response (SS-t vs SS-c) were strongly enriched for ZML1, ZML2, GATA1 and AP2/EREBP motifs. Under salt stress between genotypes (ST-t vs SS-t), ZML1 and HMG were enriched in distal DARs, and HMG showed the strongest enrichment overall in distal2 DARs. These results suggest that salt-responsive chromatin changes expose different TF binding sites in the two genotypes, with distal regions contributing most of the genotype-specific signal. The enrichment of stress-associated TF families in proximal DARs, and of different families in distal DARs, is consistent with the positional grammar of TF binding described by Morales-Cruz *et al*. (2026), in which binding-site position partitions developmental and stress-response regulation.

### Genotype-Specific Chromatin Accessibility and Expression Profiling of Candidate Genes

Several studies have implicated genes associated with transporter activity and root growth and development in the response to salinity stress (Karahara *et al*., 2021; Zhang *et al*., 2019; Do *et al*., 2016; Liu *et al*., 2016). Consistent with this, GO analysis of the DAR-DEGs showed enrichment for root development, transport, and redox and detoxification processes. We therefore visualized ATAC-seq and RNA-seq signal profiles of selected DAR-DEGs. The DAR-DEG encoding PIN6, an auxin transporter previously associated with reduced lateral root emergence (Cazzonelli *et al*., 2013), showed higher expression and greater chromatin accessibility in the ST-c and ST-t conditions than in SS genotype **(Figure 6a**). The phosphate transporter gene *PHT2;1*, the potassium transporter gene *KUP4* (*TRH1*), and the nucleotide-sugar transporter gene *GGLT1* also showed increased accessibility at upstream regions (5.5 kb, 25 kb and 22 kb from the gene, respectively) and higher expression in the tolerant genotype (**Figure 6a**). The root-type ferredoxin-NADP reductase gene (*RNFR*) likewise showed higher accessibility and expression in the tolerant genotype than in the sensitive one (**Figure 6a**). Because loss of RNFR function causes stunted root growth (Monden *et al*., 2025), its elevated expression may help the tolerant genotype maintain normal root growth under both control and salt conditions. The tolerant genotype also showed higher expression of an *ERF023*-like gene (**Figure 6a**). ERF proteins, members of the AP2/ERF transcription factor family, are associated with abiotic stress responses and bind *cis*-regulatory elements that regulate root phenotype (Licausi *et al*., 2013).

**Figure 6:**
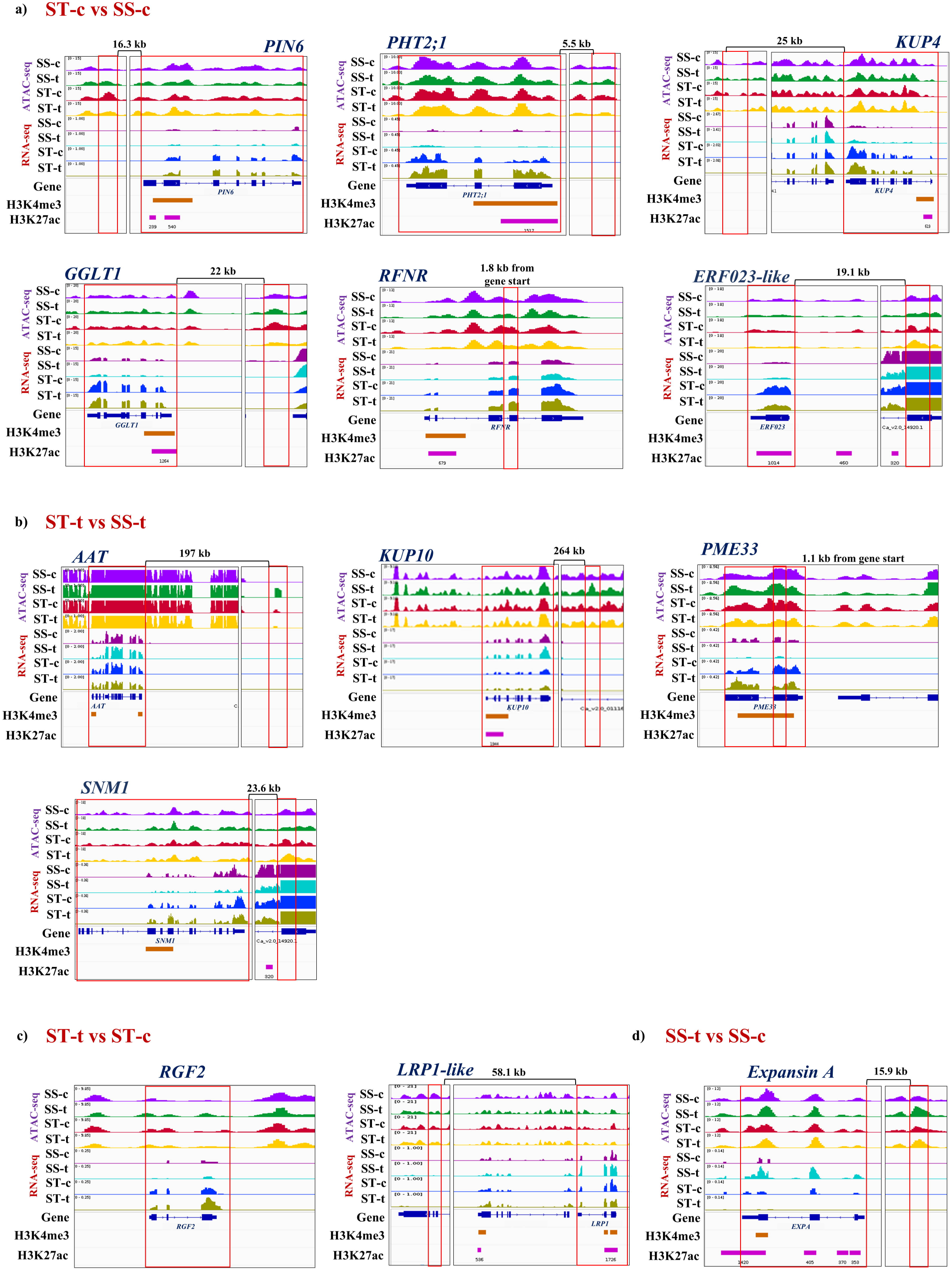
Differentially accessible regions (DARs) cause changes in gene expression. Showing IGV views of DARs lying in flanking regions or within gene of DEGs associated in **a)** ST-c vs SS-c, **b)** ST-t vs SS-t, **c)** ST-t vs ST-c, **d)** SS-t vs SS-c.

In contrast, under salt stress the sensitive genotype showed increased accessibility and expression of a sodium-coupled neutral amino acid transporter-like gene (*AAT*), involved in amino acid transport and nitrogen metabolism, and of *KUP10* (**Figure 6b**). These two genes are associated with potassium homeostasis and plant growth (Ahn *et al*., 2004). Among genes related to cell wall remodelling, the *PME33* locus (annotated as pectinesterase inhibitor 33-like) showed higher accessibility (1.1 kb upstream) and expression in the tolerant genotype than in the sensitive genotype under salt stress (**Figure 6b**). Overexpression of *PME33* has been shown to reduce lateral root number (Gigli-Bisceglia *et al*., 2022; Wachsman *et al*., 2020). The DNA repair gene *SNM1* showed reduced expression in the sensitive genotype under salt stress, whereas its expression was maintained in the tolerant genotype under both control and treated conditions (**Figure 6b**), suggesting a better capacity to cope with ROS accumulation in the tolerant genotype. SNM1 is a DNA cross-link repair protein involved in responses to ROS-induced DNA damage (Molinier *et al*., 2004) and may indirectly help sustain cell division in the root apical meristem (Ubogoeva *et al*., 2021).

We also identified DAR-DEGs encoding regulators of root meristem activity and lateral root development. The *ROOT MERISTEM GROWTH FACTOR* family gene *RGF2* showed higher expression and accessibility under salt stress in the tolerant genotype (**Figure 6c**). *RGF2* encodes a small, secreted signalling peptide that mediates cell-to-cell communication in the root tip, maintaining the stem-cell niche and meristematic cell proliferation, and its knockdown shortens the primary root (Matsuzaki *et al*., 2010; Cederholm *et al*., 2015; Shinohara *et al*., 2016). In contrast, a *LATERAL ROOT PRIMORDIUM 1*-like gene (*LRP1*-like) showed decreased expression and accessibility in the tolerant genotype under salinity, whereas it increased in the sensitive genotype (**Figure 6c**). *LRP1* is an auxin-inducible gene expressed in the primary root meristem and has been reported to influence auxin homeostasis, reducing lateral root number and increasing primary root length (Singh *et al*., 2020). *Expansin A* (*EXPA*), which encodes a cell wall-loosening protein that enables wall expansion under turgor pressure, affects primary root elongation, root hair growth and lateral root emergence (Ramakrishna *et al*., 2019). *EXPA* expression and accessibility increased in the sensitive genotype under salt stress (**Figure 6d**). This may alter xylem development and indirectly increase Na uptake (Feng *et al*., 2025), so repression of *EXPA* in the tolerant genotype could limit Na accumulation. Overall, differential chromatin accessibility at these loci coincides with genotype-specific expression of genes controlling root growth, ion transport and stress response, and may contribute to the divergent salt tolerance of the two genotypes.

## DISCUSSION

Biotic and abiotic stresses trigger stress-response programmes that help plants withstand adverse conditions, but the strength and nature of these responses can differ among genotypes of the same species, producing tolerant or susceptible phenotypes. Among abiotic stresses, salinity is a major constraint on plant growth and crop yield, which makes understanding its tolerance mechanisms a priority. In this study, we compared two chickpea genotypes with contrasting responses to salt stress. In addition to profiling transcriptomic changes, we mapped open chromatin by ATAC-seq in both genotypes under control and salt conditions, to examine how chromatin organisation and regulatory regions shape gene expression and its regulation. Genome-wide mapping showed no chromosomal bias in accessible chromatin regions (ACRs) in either genotype or condition. Most ACRs (77-89%) were intergenic, consistent with reports in other plants that distal accessible regions are enriched for regulatory elements such as enhancers (Zhu *et al*., 2015; Oka *et al*., 2017; Lu *et al*., 2019;), suggesting that much of the regulatory response to salinity in chickpea may act through distal elements. The tolerant genotype (ST) had a higher proportion of ACRs in genic and promoter-TSS regions than the sensitive genotype (SS), and this distribution was common between control and salt conditions, which may reflect a constitutively accessible, "primed" chromatin state at stress-responsive genes. In contrast, SS showed a salt-dependent shift in ACR distribution and reduced accessibility around genic regions, indicating a stress-induced change in chromatin state. Together, these results point to genotype-specific chromatin dynamics under salinity, with ST maintaining a stable accessibility landscape. Our ACR analysis showed that smaller fraction of accessible regions lay within proximal regions while majority lay within distal and distal2 regions, supporting their potential to regulate nearby genes. GO analysis of these ACR-associated genes revealed enrichment for functions central to salinity response, including redox balance, cell wall modification, transcriptional regulation, ion and solute transport, and DNA damage repair. This indicates that genes associated with stress-responsive biological processes are enriched among the identified ACRs, although their accessibility and expression patterns may vary between genotypes and in response to salinity stress. The enrichment of chromatin remodelling genes among exonic and intronic ACRs, also hints at possible feedback, in which regulators of chromatin state are themselves under chromatin control. The tolerant genotype had a higher proportion of ACRs and a larger fraction overlapping with the active marks H3K4me3 and H3K27ac, suggesting a more constitutively active regulatory landscape. In contrast, sensitive genotype showed a greater salt-induced increase in H3K4me3 and H3K27ac marked ACRs, consistent with stress-triggered activation.

Further, we identified 12,206 DARs, with the largest number (4136) distinguishing the two genotypes under control conditions, which suggests that much of the regulatory difference between the tolerant and sensitive genotypes is established before stress. Most DARs lie in the distal intergenic regions, pointing to distal regulatory elements as the main sites of both genotype differences and salt responses. Although active marks were more frequent across distal ACRs in the tolerant genotype, distal DARs that responded to salt in the sensitive genotype showed the highest overlap with H3K27ac and H3K4me3, suggesting that stress-induced remodelling in the sensitive genotype targets active distal elements, while the tolerant genotype is already more active at baseline. Few DARs showed similar accessibility changes across genotypes or conditions (25 salt-responsive DARs shared between genotypes; 267 of 6,703 shared between genotypes under control and salinity stress conditions), indicating that rather than a common salt-response programme, accessibility changes are largely genotype- and condition-specific. This suggests that the contrasting salt tolerance arises from genotype-specific regulation of distinct genes and pathways. GO analysis of these genotype- and condition-specific DARs indicated that the two genotypes engage different functional programmes under salinity. DARs that gained accessibility only in the tolerant genotype under salt were linked to the genes for tocopherol cyclase, acetylglutamase kinase, heme transporter, anaerobic respiration, aspartic type endopeptidase, regulation of autophagy, de novo L-methoionine biosynthesis, photosynthesis none of which were enriched in the sensitive genotype, suggesting that tolerance involves activation of metabolic and regulatory genes. In contrast, DARs specific to or opposite in the sensitive genotype were linked to DNA repair, vesicle trafficking and ER protein retention, consistent with a response dominated by cellular stress and damage. Motif analysis of these proximal and distal DARs in the tolerant genotype were enriched for binding sites of stress-associated TF families, including MYB, NAC, ABI3/VP1 and bZIP, whereas genic DARs were enriched for a different set (e.g. WRKY, ARF, TCP and ARID), suggesting that salinity-induced chromatin changes expose region-specific sets of TF binding sites that may shape the tolerant genotype’s transcriptional response. The enrichment of ARID binding sites in genic DARs is notable, as ARID proteins are components of the PEAT complex, which mediates histone deacetylation and heterochromatin silencing, pointing to a possible role for chromatin-based repression in regulating genic regions.

Identification of DEGs in tolerant and sensitive genotypes under salinity stress suggest that the tolerant genotype was transcriptionally distinct from the sensitive genotype under control conditions, with higher expression of genes for oxidative stress response, nucleosome assembly, microtubule-based movement and cell cycle, while sustained up-regulation of oxidative stress genes was observed under salt stress consistent with a partly primed state. Under salt, however, specific transport genes were higher in each genotype (for example *KUP4* in the tolerant and *KUP10* in the sensitive genotype), suggesting that tolerance depends on specific transporters rather than change in the overall level of transport gene expression. Further, a large number of DARs associated with DEGs were identified in SS and ST genotype under salinity stress reflecting on the genotype-based differences that may activate respective stress responses under salt stress. The two genotypes differed in the kind of chromatin response they mounted to salinity stress. In the sensitive genotype, loci that lost both accessibility and expression were enriched for cation transport, metal ion binding and potassium channel activity. Because maintaining cytosolic K /Na homeostasis is central to salinity tolerance (Munns and Tester 2008; Shabala and Cuin 2008), coordinated closing of transport-gene chromatin is a plausible contributor to sensitivity. The tolerant genotype showed fewer enriched terms, all among up-up DAR-DEGs: for NADH/NAD balance and glycerol supply, lignin and phenolic antioxidants, and apoplastic proteolysis and callose turnover.

The sensitive genotype thus appears to lose transport capacity, whereas the tolerant genotype gains a narrower set of redox and cell-wall functions. Under control conditions, loci more accessible and more expressed in the sensitive genotype were enriched for lateral root and root hair development, polar auxin transport, and phosphate, sulfate and zinc transport, a profile of root proliferation and nutrient foraging. Because salt reshapes root architecture through auxin redistribution (halotropism; Galvan-Ampudia *et al*. 2013), a strongly auxin-weighted baseline could constrain adjustment under salinity as evident by root architecture of sensitive and tolerant genotype under salinity stress. The accompanying peroxidase, antioxidant and methylglyoxal-detoxification terms may belong to the same developmental module rather than signalling a pre-activated stress state, since root hair and lateral root growth depend on apoplastic ROS and peroxidase activity.

In the tolerant genotype, higher baseline accessibility marked adaxial/abaxial polarity specification, amino acid and dicarboxylic acid transport, and protein glutathionylation. Polarity regulators such as HD-ZIP III genes also pattern root vascular tissue (Carlsbecker *et al*. 2010), so may regulate Na movement through the xylem. Amino acid and dicarboxylate transport and glutathionylation relate to nitrogen–carbon metabolism and redox buffering. Such a pre-configured state resembles the constitutively elevated stress-gene expression reported in the halophyte salt cress (Taji *et al*. 2004). Under salinity, the sensitive genotype retained higher accessibility and expression at genes for response to high light intensity and the pentose-phosphate shunt. The oxidative pentose-phosphate pathway supplies NADPH to glutathione- and thioredoxin-based antioxidant systems, and G6PDH activity rises in salt-stressed roots of some species (Liu *et al*. 2007). This signature therefore more likely reflects a compensatory response to higher oxidative load than superior protection. The tolerant genotype retained higher accessibility at molybdate transport, toxin catabolism and ion binding genes. Molybdate uptake supports synthesis of the molybdenum cofactor, on which ABA biosynthesis (through aldehyde oxidase) and nitrate and sulfite metabolism depend.

Motif enrichment analysis suggests proximal DARs showed weak enrichment, mainly for AtHB, ABI3/VP1 and AtIDD motifs in the tolerant genotype’s salt response and VRN1 between genotypes under control. HD-ZIP I factors such as AtHB6, AtHB7 and AtHB12 participate in ABA signalling (Himmelbach *et al*. 2002, Söderman *et al*., 1996; Valdés *et al*., 2012), consistent with an ABA-linked component in the tolerant genotype., while ABI3 controls a largely ABA-dependent regulon expressed during seed maturation (Mönke *et al*., 2012). These families link to ABA signalling and MAPK-dependent salt signalling. IDD4 is phosphorylated by MPK6 in response to salinity (Rawat *et al*., 2023). Distal DARs in the same comparison were enriched for MYB41 and C2H2 motifs. MYB41 is induced by salt and osmotic stress (Lippold *et al*., 2009) and promotes suberin biosynthesis (Kosma *et al*., 2014). C2H2 zinc-finger proteins are major regulators of abiotic stress responses (Han *et al*., 2020). Binding sites for NTL8, MYB55 and IDD2/GAF1 were enriched in distal2 DARs. NTL8 mediates salt-responsive flowering through FT and gibberellic acid (GA)-mediated salt signalling during seed germination (Kim *et al*., 2007, Kim *et al*., 2008). IDD2/GAF1 acts with DELLA proteins in GA homeostasis and signalling (Fukazawa *et al*., 2014). By contrast, NTL8 and GAF1/IDD2 have been shown by ChIP to bind the promoters of specific target genes (Tian *et al*., 2017; Fukazawa *et al*., 2014). The rice MYB OsMYB55 improves heat tolerance and modulates amino acid metabolism (El-Kereamy *et al*., 2012). Their enrichment in DARs near DEGs suggests that regulators linking environmental cues to GA signalling and metabolic adjustment may be engaged in the tolerant genotype under salt. In the control comparison (ST-c vs SS-c), E2FA and TRP2 motifs were enriched in distal DARs and a VRN1 (B3-domain) motif in proximal DARs. E2F targets include genes for cell cycle regulation, DNA replication and chromatin dynamics (Vandepoele *et al*., 2005). AtTRP2 binds plant telomeric DNA (Hwang *et al*., 2005), and telo-box motifs co-occur with TCP-binding sites in the promoters of many genes expressed in cycling cells, including cell cycle and ribosomal protein genes (Tremousaygue *et al*., 2003). HMG motifs were most strongly enriched in ST-t vs SS-t, in distal and distal2 DARs, pointing to genotype-specific features of distal regulatory regions under salt. Plant 3×HMG-box proteins associate with mitotic and meiotic chromosomes (Pedersen *et al*., 2011). HMG-box factors could therefore influence the accessibility and organisation of distal elements. AP2/ERF factors have been implicated in enhancer-driven regulation of abiotic stress responses in maize (Fagny *et al*., 2021), and AP2/ERF motifs were enriched in distal DARs of the sensitive genotype’s salt response (SS-t vs SS-c). ZML1 and ZML2 are GATA/CCT-domain transcriptional activators of cryptochrome-dependent excess-light responses (Shaikhali *et al*. 2012), so ZML-bound distal elements are candidate regulators of the high-light and antioxidant program in the sensitive genotype. The prominence of stress-associated motifs (AP2/EREBP, ZML) among distal DARs under salt in sensitive genotype or between genotypes, indicate that salinity remodels distal elements, or that some distal DARs reflect genotype-specific sequence variation. Together, these data suggest that tolerance is associated with a pre-set chromatin state favouring transport, vascular and redox functions. Sensitivity is associated with a root-proliferative baseline and a broader, partly compensatory salt response in which distal elements may play an important role.

Several genes among the DAR-DEGs link auxin transport, nutrient handling and cell wall properties to root development. Among these, PIN6 encodes an auxin transporter that regulates auxin homeostasis and influences lateral root development (Cazzonelli *et al*., 2013). Its higher accessibility and expression in the tolerant genotype are consistent with the genotype’s lower lateral root number relative to the sensitive genotype. A sparser root system may be adaptive under salinity. Remodelling of root architecture is thought to contribute to ion exclusion, and different architectural strategies partly correlated with ABA sensitivity and Na /K ratios (Julkowska *et al*., 2014). A tolerant rice genotype also showed reduced lateral root density and root surface area under salt, with Na and K content correlated with root geometry (Ijaz *et al*., 2019). Phosphate nutrition may contribute to the same pattern. PHT2;1 is a chloroplast-envelope Pi transporter that affects Pi allocation within the plant and Pi-starvation responses, including the expression of Pi-starvation response genes (Versaw and Harrison, 2002). It has also been characterised as a low-affinity transporter (Daram *et al*., 1999). Pi deficiency typically increases root hair length and density and, in many conditions, lateral root branching (Kohli *et al*., 2022). The higher PHT2;1 expression in the tolerant genotype could therefore reflect better internal Pi allocation and a weaker Pi-starvation stimulus for root proliferation, although tissue Pi status was not measured in our study. KUP4/TRH1 is a HAK/KUP/KT K transporter that jointly modulates intracellular ionic gradients and polar auxin transport to drive root epidermal cell differentiation and gravitropism, and loss of TRH1 function produces tiny root hairs and defective gravitropism (Templalexis *et al*., 2022). It therefore connects K homeostasis and auxin-dependent root development, which is relevant under salinity. GGLT1 supplies GDP-L-galactose for rhamnogalacturonan-II, and plants with suppressed GGLT1 show impaired RG-II borate cross-linking and a loss of cell wall integrity under salt stress (Sechet *et al*., 2018). Together, these DAR-DEGs indicate that changes in chromatin accessibility are associated with genes involved in auxin-mediated root patterning, K and Pi homeostasis, and cell wall composition. Collectively, these changes may contribute to restricting salt uptake while maintaining nutrient homeostasis in the salt-tolerant genotype, distinguishing it from the sensitive genotype.

## MATERIALS AND METHODS

### Plant growth and materials

Two chickpea genotypes ICCV2 (SS) and JG62 (ST) were used in the study. 10-day old seedlings of SS and ST genotypes were subjected to salt stress conditions (SS-t/ST-t) with 100 mM NaCl every alternate day for 6 days at 25. Roots of 16-day old plants in three biological replicates were then harvested for phenotyping and sample preparation

### Nuclei isolation

The harvested whole root tissues from four conditions (SS-c, SS-t, ST-c and ST-t) were grinded in liquid nitrogen and were processed as per instructions provided by the manufacturer (Sigma, CELLYTPN1) to isolate nuclei using CELLYTPN1 kit from Sigma as per manufacturer instructions. The nuclei were stained with DAPI. PCR was performed with nuclei preparation for nuclear and mitochondrial genes.

### ATAC library preparation

ATAC library preparation kit from Diagenode (**C01080002**) was used to prepare library according to the protocol recommended by the company. The nuclei samples from all samples (∼75,000) were first incubated with Tn5 transposase (loaded) followed by column purification of the fragments obtained after transposition reaction. The “transposase adapter sequence” containing fragments were then used for performing PCR amplification using index primers (**C01011034**). Size selection and purification of amplified fragments was finally performed to obtain ready to run libraries. Quality control for libraries was done by Qubit quantification and TapeStation run to confirm the size distribution of libraries across all samples. Libraries were sequenced on Illumina platform (NovaSeq 6000) to obtain approximately 60 million 150 bp paired-end reads per sample.

### RNA-seq sample preparation

Whole root tissue was harvested for 16-day old control (SS-c/ST-c) and salt stressed (SS-t/ST-t) plants and were used to isolate RNA using Qiagen RNA isolation kit. RNA integrity was confirmed through Qubit quantification and TapeStation followed by cDNA libraries synthesis from all samples. Sequencing was performed on Illumina platform (NovaSeq 6000) to obtain approximately 60 million 150 bp paired-end reads per sample.

### Data analysis

Quality control for the raw data obtained from sequenced ATAC libraries and input samples was performed using FastQC tool followed by removal of adapter sequences using Cutadapt. The reads were trimmed from 5’ end for 12 bp and reads equal to or greater than 62 bp (for ATAC library) or 80 bp (for input samples) were filtered for further analysis. Mapping of high-quality filtered reads across all samples was done using Bowtie2 on kabuli genome version 2 (Garg *et al*., 2022) using default parameters. The sorted mapping output files were used for peak calling using MACS3 under default parameters. RUVseq (at k=1) followed by DESeq2 in R was used to identify differentially accessible regions (DARs). For RNA-seq analysis, quality control was performed on the raw data, followed by mapping of high-quality reads using Hisat2. The mapped files were further used to assemble transcripts using Stringtie3 followed by count matrix generation. Finally, DESeq2 was used to identify differentially expressed genes (DEGs).

### Genomic and gene ontology annotation

Distribution of obtained ACRs and DARs in different genomic features was performed with HOMER. ACR were categorized based on the distance with respect to a nearby gene we characterized them into proximal (±2kb), distal (±2-20kb) or distal2 (±20-50kb) using BEDTools suite. Similarly, ACRs in proximal, distal or distal2 regions of DEGs were identified. Further gene ontology enrichment was performed using BinGO tool in Cytoscape using kabuli annotation file and plotted using R using ggplot2.

### Co-relation of accessible regions with gene expression

To understand how the changes in accessibility affect gene expression we compared the fold change values of DARs as well DEGs and distributed them into four categories or quadrants i.e., ATAC-up vs RNA-up (up-up), ATAC-down vs RNA-down (down-down), ATAC-up vs RNA-down (up-down) and ATAC-down vs RNA-up (down-up) respectively. R was used to make quadrant plots of fold change (ATAC) vs fold change (RNA).

### Motif analysis

Sequences for proximal, distal as well as distal2 ACRs and DARs were analysed with the MEME suite with center positional alignment and STREME/MEME. E-value cut off of 0.05, motif width was 6-15 bp using JASPAR-Plants (non-redundant) and Arabidopsis DAP motif databases.

### Visualization of candidate regions

For visualising the coverage across samples of ATAC seq as well as RNA seq, bigwig files (.bw) were uploaded on Integrative Genomics Viewer tool. H3K4me3 and H3K27ac co-ordinates were visualized using .bed files and the gene features were represented using .gtf file available for chickpea genome.

## Data availability statement

All sequencing data will be made publicly available upon acceptance of the manuscript for publication.

## AUTHOR CONTRIBUTIONS

R.G.: Conceptualization, funding acquisition and resources; S.S.: performed experiments, data collection; R.G. and S.S.: Computational analysis and data curation; R.G. and S.S.: Writing - review and editing; R.G.: Project administration and supervision.

## ACKNOWLEDGEMENTS

We would like to thank Namra Ali and Ayushman Banerjee for help with transcriptome analysis. We are thankful for the equipment facility at Centre of Excellence in Epigenetics (CoEE, Shiv Nadar Institution of Eminence).

