## Supplementary Figures for "Genotype-dependent differential chromatin accessibility and gene expression under salinity stress in chickpea"

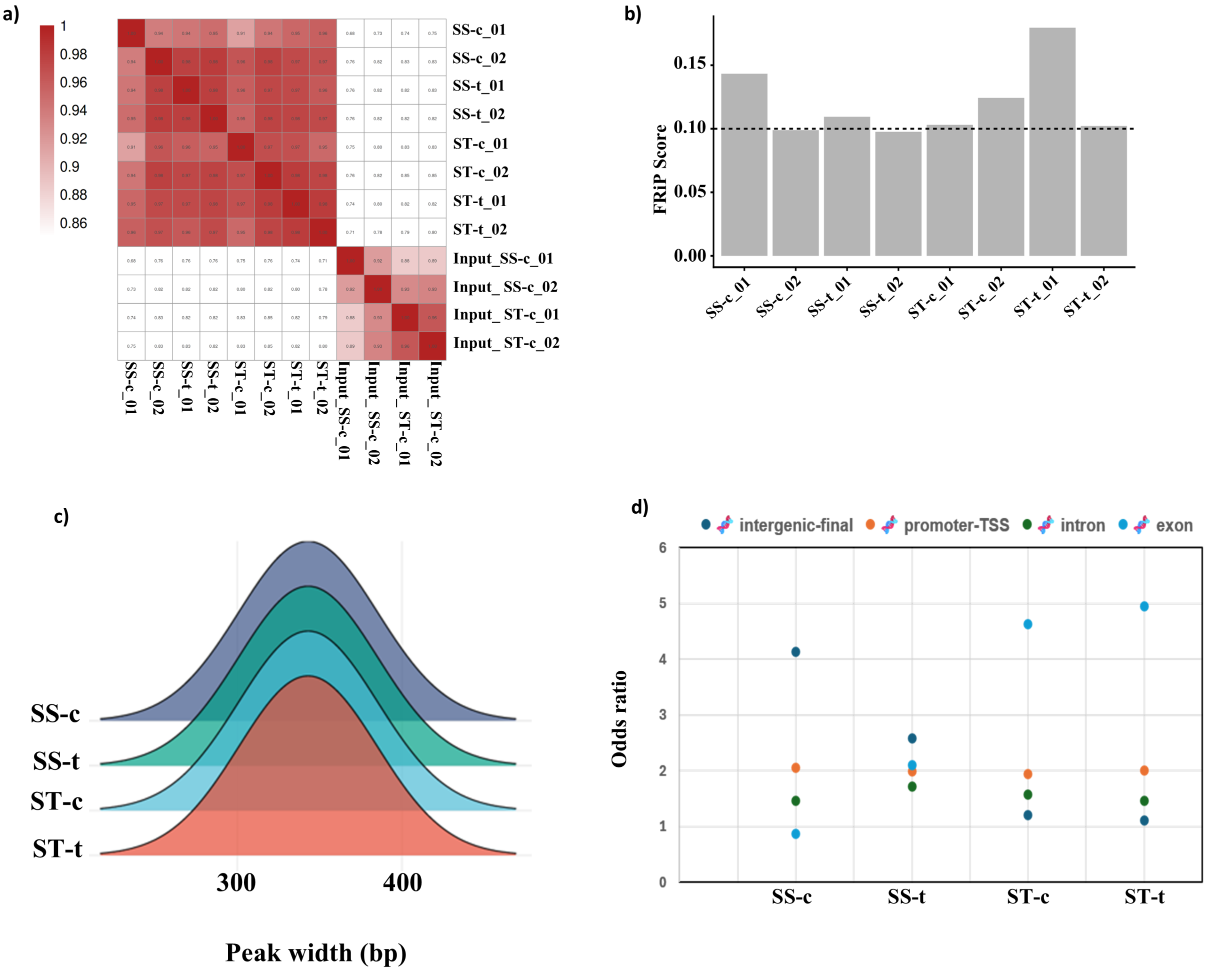


**Supplementary Figure 1.** **(a**) Correlation between the ATAC-seq samples and the input controls. **(b)** FRiP (fraction of reads in peaks) scores for the peaks called in each replicate of each sample. **(c)** Distribution of peak widths in each sample. **(d)** Odds ratios for peak enrichment across genomic features in each sample.

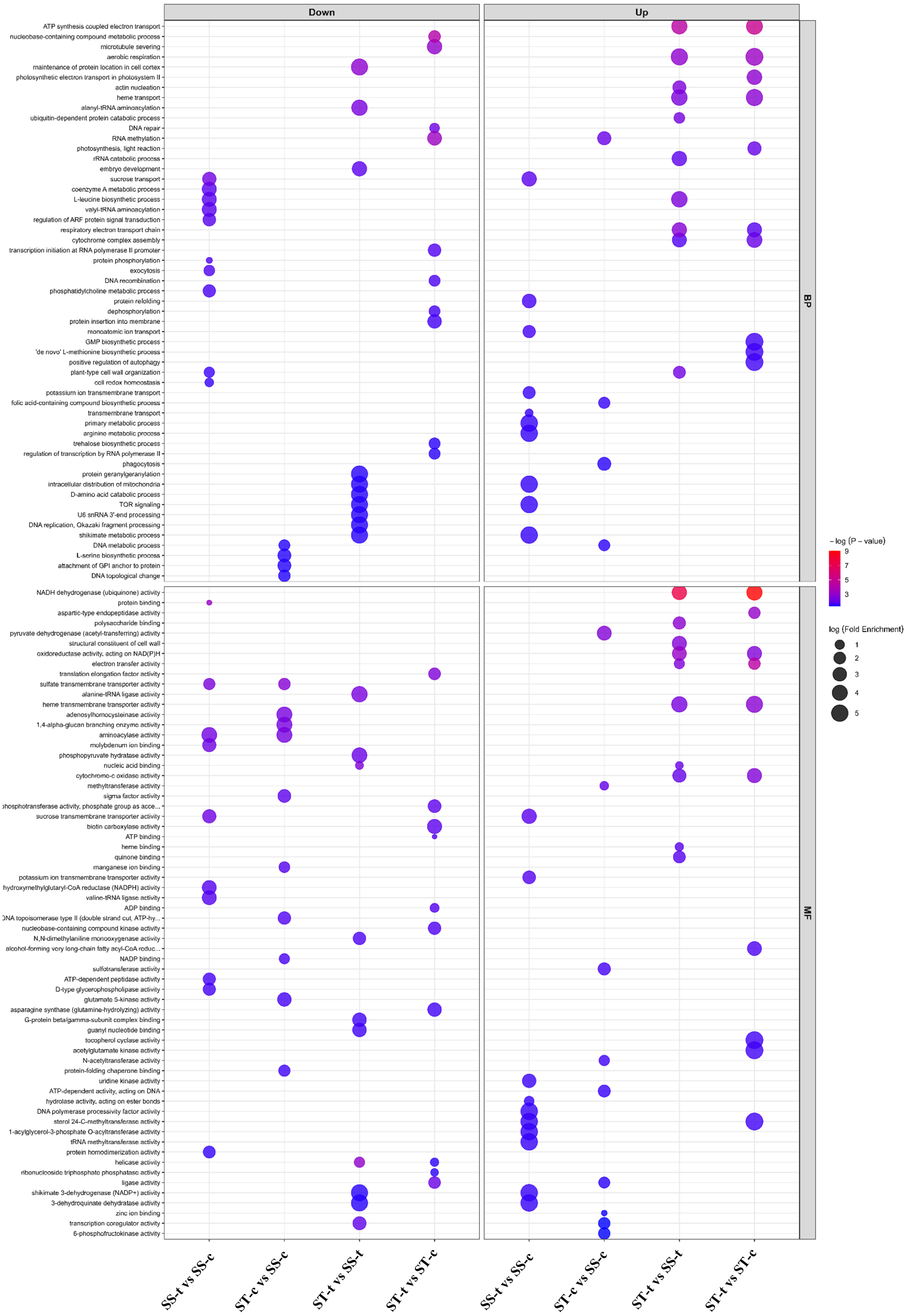


**Supplementary Figure 2.** GO enrichment of all DARs specific in different comparisons as labelled in the on the X-axis.

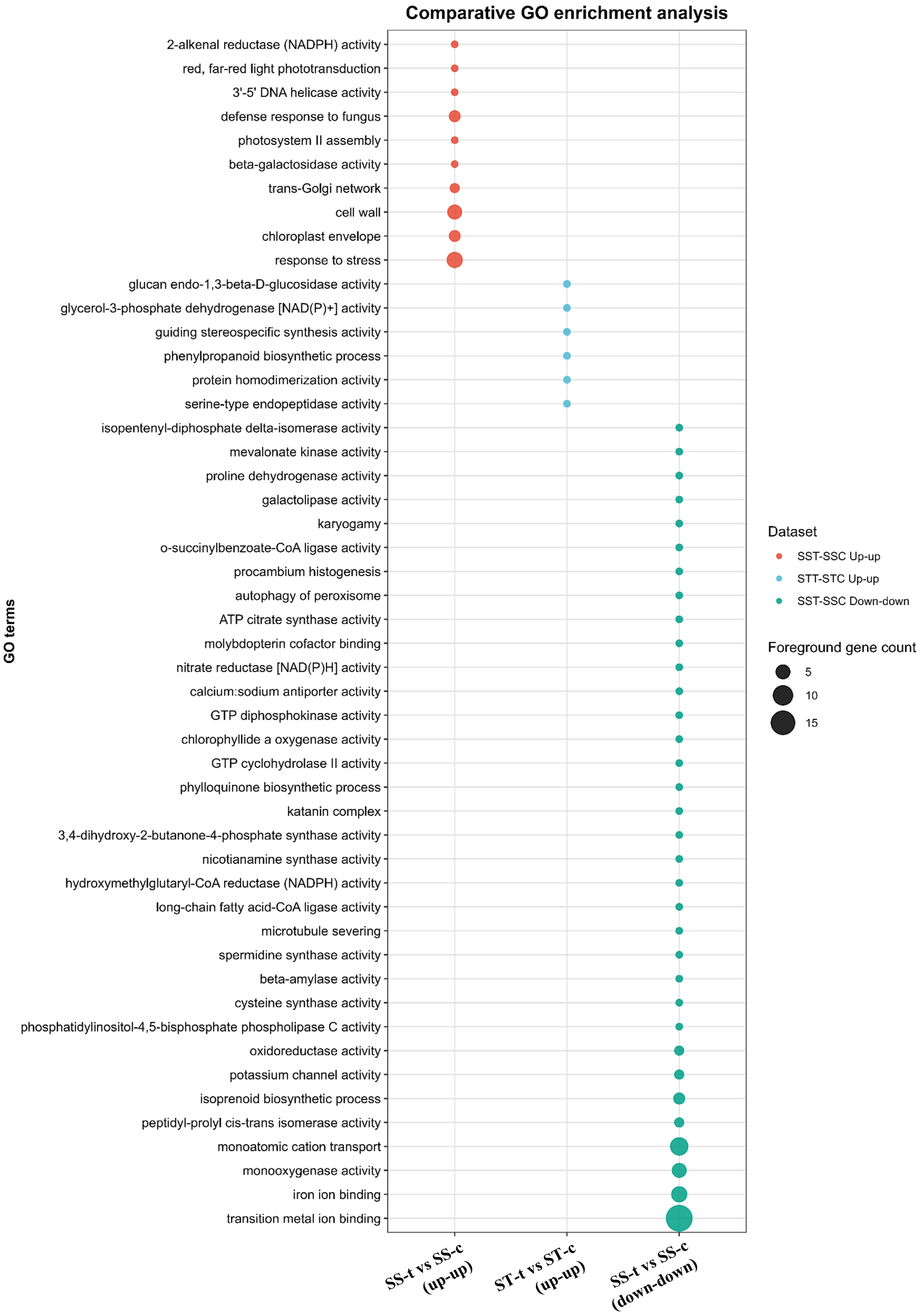


**Supplementary Figure 3.** GO enrichment of DEGs with concordant changes in chromatin accessibility: upregulated genes with increased accessibility (up-up) and downregulated genes with decreased accessibility (down-down) in SS or ST genotypes under salinity stress.

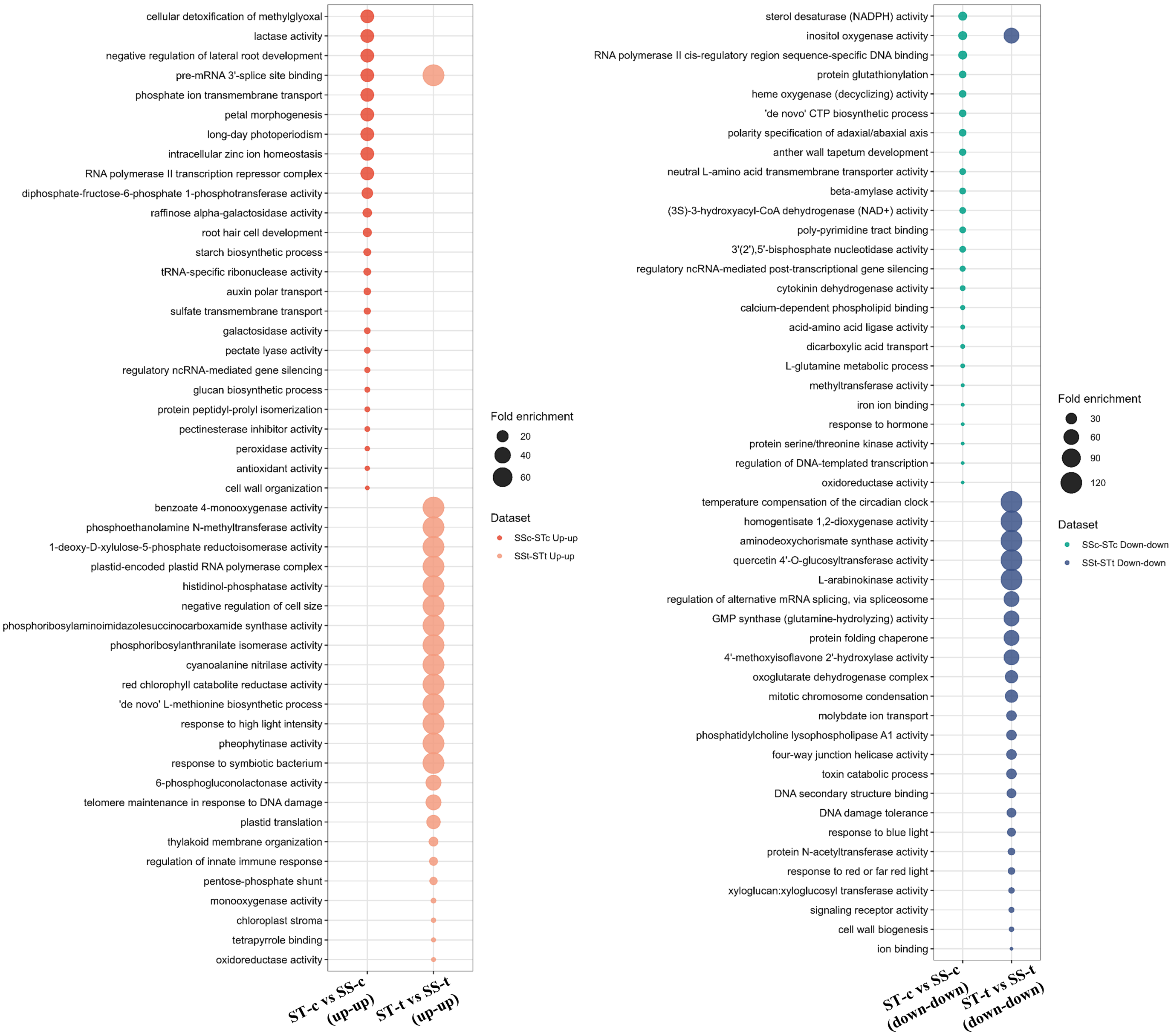


**Supplementary Figure 4.** GO enrichment of DEGs with concordant changes in chromatin accessibility: upregulated genes with increased accessibility (up-up) and downregulated genes with decreased accessibility (down-down) in ST vs SS genotypes under control and salinity stress.
